# Neuromodulators are involved in the adaptive shift in response strategy

**DOI:** 10.64898/2026.12.01.770584

**Authors:** Audrey Siu, Malika Kahlon, Yi Qing Yvette Ni, Catharine Rankin

**Author notes:** These authors contributed equally to this work and share first authorship (Audrey Siu, Malika Kahlon, Yi Qing Yvette Ni).

## Abstract

Habituation is a type of non-associative learning in which a decrement in response after repeated exposure to a stimulus is observed. In the model organism *Caenorhabditis elegans* (*C. elegans*), this habituation response is seen as a decrease in magnitude and frequency of moving backwards after a mechanosensory tap. Although there is a common belief that habituation is simply animals learning to ignore the stimuli, Ardiel et al., (2017) found that with optogenetic stimulation of the *C. elegans’* ASH nociceptive neurons, which signal potentially lethal cues, there was a decrease in backward movement alongside an increase in forward movement in between stimuli. Thus, worms’ shift their behavioral response strategy from simply decrementing backwards movement to simultaneously increasing forward movement between stimuli leading to greater dispersal away from the site of stimulation. Here, we follow up on this finding to investigate whether a similar shift is seen after repeated delivery of a mechanosensory stimulus, a tap. We found that over repeated taps, worms exhibited the same increase in dispersal seen in Ardiel et al (2017), and we demonstrated that this behavior was mediated by a number of neuromodulators. Interestingly, while neuropeptides were important for increasing locomotory arousal over taps, dopamine and tyramine were responsible for reducing locomotory arousal. Multiple behavioral analyses reveal that this shift in response strategy is a combination of different behaviors: dispersal speed and responses duration, both of which are mediated by neuromodulators. Together, they create the overall dispersal distance showing the complex plasticity of habituation behavior.

## Introduction

Habituation, defined as a progressive decrease in response to a repeating stimulus, is a fundamental way animals learn and adapt to their environment. Since 1990, our lab has been dissecting the molecular mechanisms of habituation using the nematode, Caenorhabditis elegans (*C. elegans*) (Rankin et al., 1990; Ardiel and Rankin, 2010). It is believed that by ignoring repeating stimuli that do not predict the advent of good or bad events, habituation allows organisms to conserve their energy to respond to stimuli pertinent to their survival. Therefore, habituation is considered a fundamental form of learning that acts as a “cognitive building block” that supports higher cognitive functions, such as saliency mapping and spatial learning (McDiarmid et al., 2019; McDiarmid et al., 2017; Sanderson & Bannerman, 2011).

Research has shown that the behavioral characteristics of habituation are conserved across a wide range of organisms including humans (Geer, 1966), single celled protozoa (Wood, 1969), cats (Groves & Thompson, 1970), rats (Davis, 1970), sea slugs (Kanz et al., 1979), zebrafish (Peeke & Peeke, 1973), fruit flies (Duerr & Quinn, 1982), leeches (Boulis & Sahley, 1988), and roundworms (Rankin et al., 1990). The conservation of habituation characteristics across species suggests that the underlying neural and molecular mechanisms of habituation may be conserved, making research on habituation using animal models directly applicable to humans (Merchie & Gomot, 2023).

Unlike vertebrates, such as mice, that have millions of neurons (Makarova et al., 2021), *C. elegans* have only 302 neurons, making it possible to map the neuronal circuitry involved in this behavior at the level of single neurons (Bozorgmehr et al., 2013). Furthermore, its rapid life cycle, transparency, small nervous system, and fully sequenced genome make it a powerful organism for neurobiological and genetic research (Corsi et al., 2015). *C. elegans* show mechanosensory habituation in response to a mechanical tap to the Petri-dish. Following a tap, worms make a rapid backwards movement (a reversal) known as the tap withdrawal response (Bozorgmehr et al., 2013; Rankin et al., 1990). With repeated tap stimuli, this response habituates which is measured by a decrease in reversal magnitude and frequency (Wicks & Rankin, 1997). Using our high-throughput machine-vision tracking system, the Multi-Worm Tracker (MWT), we can simultaneously record the behavior of dozens of worms in response to a tap (Swierczek et al., 2011).

In 2017, Ardiel et al., (2017) found that *C. elegans* also habituate to optogenetic stimulation of ASH nociceptor neurons, which detect potentially harmful mechanical, chemical, and osmotic stimuli. This finding was inconsistent with the notion that habituation is merely learning to ignore stimuli, as the ASH neurons detect stimuli that may be fatal for *C. elegans* to ignore (Ardiel et al., 2017). In a deeper investigation of the worms’ overall behavior, Ardiel et al. (2017) observed that rather than ignoring the stimuli, the worms were actually shifting their behavioral strategy, reducing backward responses to the stimulation while also increasing rapid forward movement in between stimuli that together move the animal further away from the site of the repeated aversive stimuli. Thus, the worm’s overall response to a repeating stimulus was a combination of habituation of backward movement and sensitization of forward movement.

This expanded our understanding of the effects of a repeated stimulus on an animal to take into consideration of the effects of the stimulus on not just a single response, but also on other behaviors.

The stimulus used in Ardiel et al. (2017) was repeated optogenetic activation of a pair of putative pain neurons (ASH). In this report we investigated whether repeated mechanosensory stimulation of the touch/tap mechanosensory neurons would produce the same shift in the pattern of behavior as seen in response to ASH optogenetic stimulation. We analyzed data from wildtype worms that were given 30 mechanical taps at a 10s interval. The results are shown in Figure 1.

**Figure 1.**
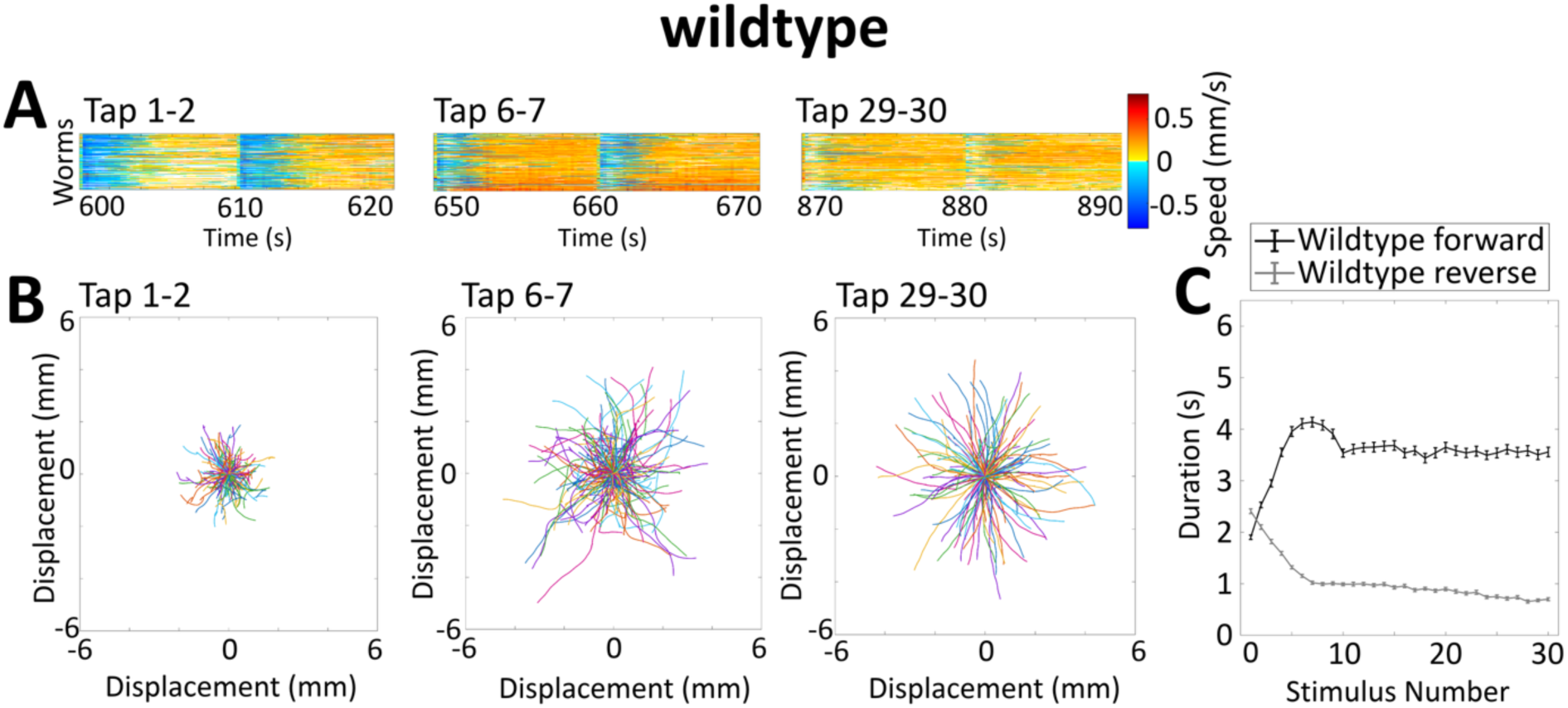
Locomotor behavior of wildtype animals in response to 30 mechanical taps delivered at 10s intervals. **(A)** Raster plots during tap 1-2, 6-7, and 29-30. Each horizontal line represents an individual worm, with blue indicating rapid backward movement and red indicating rapid forward movement. **(B)** Dispersal plots during tap 1-2, 6-7, and 29-30, with the initial position of each animal corrected to the origin (0,0) at the center. Each line represents an individual worm’s path in response to a tap. **(C)** Line graph shows the mean duration of the first reversal (gray) and the first forward movement (black) following each tap, and a total of 30 taps were delivered at 10s intervals. Error bars show standard error of the mean (SEM).

## Methods

### a) Strain Maintenance and Strains

*C. elegans* were incubated at 20°C and maintained on Petri plates containing x 10 ml of Nematode Growth Medium (NGM) agar seeded with *Escherichia coli* (OP50), as described in (Brenner, 1974). The strains used are the following:

N2 Wildtype: 95 plates
CB1112 *cat-2(e1112)*: 23 plates
VC671 *egl-3(ok979)*: 19 plates
LSC39 *pdfr-1(lst34)*: 22 plates
MT9455 *tbh-1(n3247)*: 15 plates
MT10661 *tdc-1(n3420)*: 24 plates
MT14984 *tph-1(n4622)*: 29 plates

### b) Behavioral testing

For age synchronization, first worms were pre-synchronized by placing seven 4 day old worms on an OP50 *E. coli* seeded NGM plate to lay eggs for 90 mins before being removed from the plate (Timbers et al., 2013). These plates were then incubated in a 20°C fridge. After four days, training plates were made by transferring seven worms from these pre-synchronized plates onto 50μl OP50 E. coli seeded Multi-Worm Tracker (MWT) Petri plates to lay eggs for 90 mins and then removed. After four more days, these MWT plates with an average of 50-80 adult worms per plate were used for behavioral testing.

These plates were then placed in the lab’s MWT apparatus and recorded with program version 1.2.0.2, which was used to score behavior of all of the *C. elegans* on the plate simultaneously (Swierczek et al., 2011). An acclimation period of 600s after placing worms in the apparatus preceded 30 taps administered by a metal solenoid to the side of their Petri dish at 10s interval.

### c) Image acquisition of behavior

As described in Swierczek et al. (2011), image acquisition was performed with MWT software (version 1.2.0.2). A Dalsa Falcon 4M30 camera (8 bits; 2352 × 1728 pixels, 31 Hz) and a Rodenstock 60-mm f-number 4.0 Rodagon lens under brightfield illumination (backlit with 4″ × 4.9″ light plate, Schott A08925 with ACE I illuminator) were used to visualize petri dishes in the apparatus. A National Instruments PCIe-1427 CameraLink capture card was run along with the MWT tracking software on personal computers with 3 GHz Intel Core 2 Duo processors and 4 GB of RAM. Choreography analysis software (v. 1.3.0_r1035) was used for tap-response and baseline phenotypic quantification.

### d) Statistics and Calculations

For the raster plots, individual worm speeds every 0.2s were binned and averaged before being plotted. Worm speeds were computationally capped from 0.8 mm/s to -0.8 mm/s. For the worm dispersal plots, the path of the worm throughout the entire 20 second window was plotted. 150 worms were restricted per raster plot and dispersal. For the line graphs, forward and reverse duration were calculated by measuring the length of time of the first continuous forward or first backward movement the worm made. For the first backward movement, this was restricted to the first backward movement made during the first second after the tap occurred to ensure that the response was a result of the tap.

For each strain, student t-tests between each the mutant plates and the wildtype plates they were tested against were performed for the last 3 taps of forward movement duration and the last 3 taps of backward movement duration.

Baseline data was recorded for 5 minutes prior to the first tap. For each strain, student *t*-tests were performed for the duration of forward or backward movement between each the mutant plates and the wildtype plates they were tested against *P*-values were corrected by false discovery rate correction, with alpha set at 0.05.

The line graph depicting extra movement is calculated by subtracting distance (the total mm the worm has travelled) with displacement (the mm from where the worm started to where the worm ended) covered over 20 seconds after each tap.

## Results

To visualize the locomotor behavior of wildtype animals in response to repeated mechanical stimulation, we generated raster plots, in which each horizontal line traces a worm’s speed over two consecutive taps (Fig 1A), and dispersal plots (Fig 1B), in which each line traces the trajectory and path of a worms movement over two taps with the initial position corrected to the origin (0,0). These visualizations allowed us to detect previously ignored changes in behavior. In the raster plots, we observed that as the number of taps increased, the blue lines (representing backward movement) progressively decreased, while the red lines (representing forward movement) increased, indicating a decrease in reversal duration and an increase in forward locomotion in between stimuli. The red also became more intense, particularly at taps 6 and 7. Indicating an increase in forward locomotor speed (Figure 1A). In the dispersal plots, we observed that as worm displacement increased, the trajectory became more linear with repeated stimulations (Figure 1B). We quantified both habituation and sensitization behavior by averaging the duration of backward and forward motion respectively after each tap. For backward movement, we plotted the first reversal that was initiated within 1s of the tap in order to capture the rapid response to the tap. For forward movement, we plotted the duration of the first consecutive forward movement. As observed in our previous habituation studies, we saw that reversal duration quickly habituated and dropped over taps and remained quite short from the 10th tap onwards. On the other hand, we found that duration of forward locomotion increased over taps, with a pronounced peak at taps 6 and 7 (Figure 1C). Thus, we see the same shift in behavioral strategy in response to repeated mechanosensory taps as reported in Ardiel et al. (2017) in response to optogenetic stimulation of the ASH neurons.

Ardiel et al. (2017) found that this shift in behavior in response to ASH stimulation was mediated by the neuropeptide Pigment Dispersing Factor (PDF). Because we observed the same shift in behavioral strategy in response to tap, we next tested whether this shift was mediated by neuropeptides and then specifically whether the PDF neuropeptide plays a role in the shift.

We first tested a strain of worms with a deletion in *egl-3*, which encodes an ortholog of proprotein convertase 2 that is required for the processing of a large number of *C. elegans* neuropeptides (Jacob & Kaplan, 2003). In the raster plots (Figure 2A) worms with a mutation in *egl-3,* missing a large number of neuropeptides, showed a relatively equal amount of slow forward and backward movements without the progressive increase in forward locomotion observed in wildtype animals (Figure 2A). The dispersal plots (Figure 2B) revealed that worms with mutations in *egl-3* didn’t move far from their original positions throughout the 30 taps, suggesting that, while there were forward and backward movements, worms remained in the same area rather than dispersing as the taps delivered. Overall, the *egl-3* mutants showed no change in duration of forward or reversal movement throughout the taps, with their final forward (p < 0.001) and backward duration (p = 0.016) being significantly different from wildtype worms (Figure 2C). This indicates that in addition to no shift in behavioral strategy, there was no habituation of response duration in these worms lacking a large number of neuropeptides. The absence of these adaptive changes was unlikely due to the result of impaired locomotion, as *egl-3* worms showed baseline forward and reversal locomotion not significantly different from wildtype animals (Supplementary Figure 1A-B).

**Figure 2.**
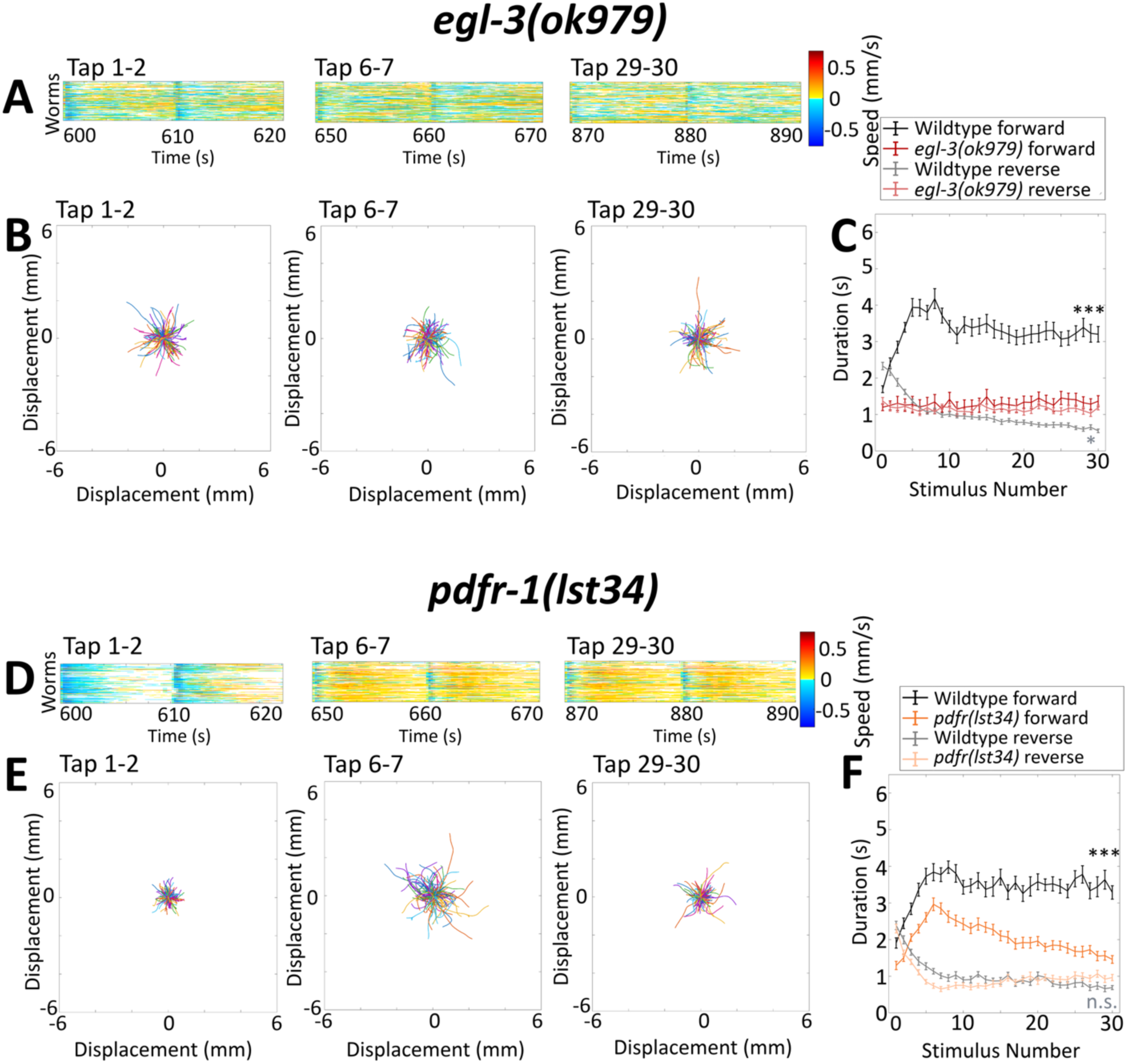
Locomotor behavior of neuropeptide mutants in response to 30 mechanical taps delivered at 10s intervals. Raster and dispersal plots depict individual worms’ responses during taps 1-2, 6-7, and 29-30. Line graphs show the mean durations of the first reversal and first forward movement following each tap for mutant and wildtype animals. Independent-samples t-tests on the mean reversal and forward locomotion durations across the final three taps (taps 28-30). Black asterisks indicate significant differences for forward locomotion; grey asterisks indicate significant differences for reverse locomotion (* *p* < 0.05, ** *p* < 0.01, *** *p* < 0.001; n.s., not significant). **(A-B)** Raster plots and dispersal graph for *egl-3(ok979)*. **(C)** Mean duration for *egl-3(ok979)*. **(D-E)** Raster plots and dispersal graph for *pdfr-1(lst34)*. **(F)** Mean duration for *pdfr-1(lst34)*.

One of the peptides cleaved by *egl-3* is the PDF peptides shown to be critical for the shift in behavioral strategy in Ardiel et al. (2017). Therefore, we tested worms with a mutation in the *pdfr-1* gene, which encodes the PDF neuropeptide receptor (Janssen et al., 2008). The raster plots (Figure 2D) showed a lack of rapid forward locomotion speed between stimuli. However, *pdfr-1* mutants still showed enhanced forward movement at taps 6 and 7, although at a lower speed than wildtype animals. Furthermore, similar to findings in Ardiel et al. (2017), reduced dispersion was observed for *pdfr-1* mutants, as they showed only a small increase in dispersal over taps (Figure 2E). Comparing the duration of backward and forward locomotion in response to taps, *pdfr-1* loss-of-function mutants show reduced sensitization behavior (*p* < 0.001), with the presence of the transient peak at taps 6 and 7 (Figure 2F). Additionally, its habituation of reversal duration was similar to that of wildtype worms further suggesting PDFs role in sensitization but not in habituation. Comparing the data from worms with a mutation in *egl-3* with worms with a mutation *pdfr-1*, we saw both similarities and differences – both showed decreased locomotor sensitization between taps compared to that seen in wildtype worms, and both showed decreased dispersal behavior. In contrast, worms with a mutation in *egl-3* showed no plasticity with repeated taps, no habituation of response duration and no sensitization of forward locomotion between stimuli while *pdfr-1* worms did. The differences between the results for the two strains suggest that other neuropeptides also play a role in the shift in behavioral strategy to repeated stimulation.

In addition to the role of neuropeptides in locomotion in *C. elegans*, other neuromodulators may also influence locomotion. Dopamine plays a known role in locomotory arousal. In *C. elegans*, tyrosine hydroxylase, the rate-limiting enzyme in dopamine synthesis, is encoded by a single gene, *cat-2*, and is expressed in all mechanosensory dopaminergic neurons (Lints & Emmons, 1999). Loss-of-function mutations in *cat-2* result in a near-complete depletion of dopamine (Sulston et al., 1975), and have previously been associated with altered habituation (Sanyal et al., 2004). In addition, dopamine-deficient worms have been found to have a higher baseline speed than wildtype animals, suggesting that they may be generally more aroused (Omura et al., 2012).

We analyzed tap habituation data from worms with a mutation in *cat-2* and observed an increase in forward locomotion above that observed in wildtype worms (more red on the raster plot). That increase persisted after tap 6 and continued to increase throughout the repeated stimulation (Figure 3A). In the dispersal plots, we observed that although the overall extent of dispersal was wildtype-like, the trajectories remained curved in *cat-2* mutants at the final taps rather than becoming straighter and longer as in wildtype worms (Figure 3B). The duration plots (Figure 3C) showed an increased forward duration at the 6th and 7th tap, which persisted all the way to the 30th tap (*p* = 0.0028). We observed that worms with a mutation in *cat-2* also showed impaired habituation, with duration of backward locomotion being longer than wildtype worms at the 30th tap (*p* < 0.001). The response to the 30^th^ tap for *cat-2* worms was smaller than the response to the first tap. However, the habituation curve for duration of reversals showed first a decrement and then drifted slowly back upwards.

**Figure 3.**
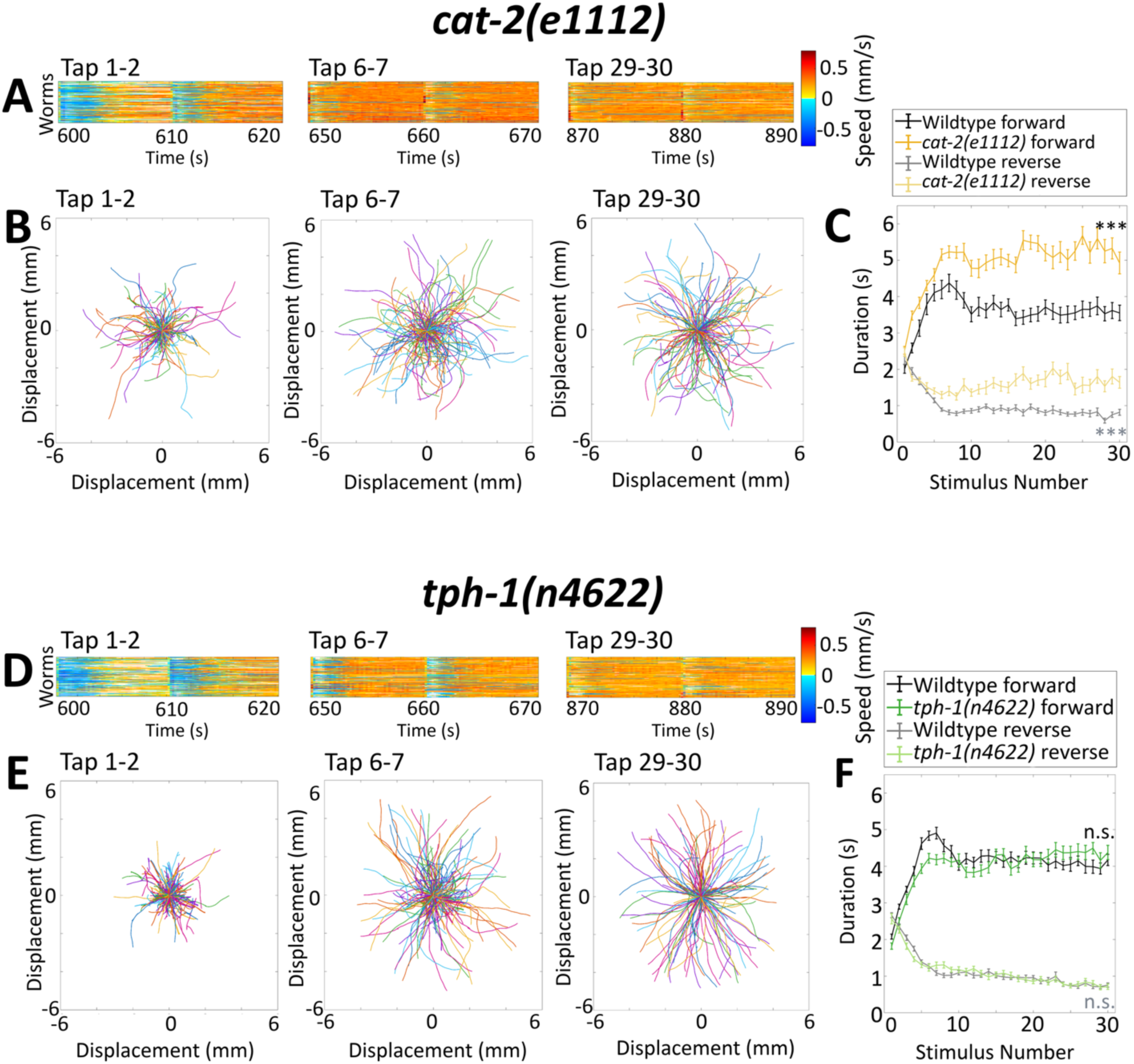
Locomotor behavior of dopamine and serotonin mutants in response to 30 mechanical taps delivered at 10s intervals. Raster and dispersal plots depict individual worms’ responses during taps 1-2, 6-7, and 29-30. Line graphs show the mean durations of the first reversal and first forward movement following each tap for mutant and wildtype animals. Independent-samples t-tests on the mean reversal and forward locomotion durations across the final three taps (taps 28-30). Black asterisks indicate significant differences for forward locomotion; grey asterisks indicate significant differences for reverse locomotion (* *p* < 0.05, ** *p* < 0.01, *** *p* < 0.001; n.s., not significant). **(A-B)** Raster and dispersal graph for *cat-2(e1112)*. **(C)** Mean duration for *cat-2(e1112)*. **(D-E)** Raster and dispersal plots for *tph-1(n4622)*. **(F)** Mean duration *tph-1(n4622)*.

The literature indicates that another catecholamine, serotonin, plays an opposing role to PDF in roaming and dwelling behaviors, and thus could potentially play a role in locomotory arousal as well (Flavell et al., 2013). To test this, we analyzed data for tap habituation with 30 taps at 10s intervals for worms with a deletion in *tph-1*, which encodes tryptophan hydroxylase, the rate-limiting enzyme in serotonin synthesis. Like the worms with a mutation in *cat-2*, worms with a mutation in *tph-1* showed more persistent increase in forward locomotion than wildtype worms but were otherwise similar to wildtype behavior (Figure 3D). Similarly, the dispersal plots showed locomotor patterns broadly similar to those of wildtype animals (Figure 3E). For mean duration of forward and backward movement worms with a mutation in *tph-1* showed initial and final forward and reversal duration levels similar to wildtype as well (Figure 3F). However, the typical peak in forward locomotion seen in wildtype worms at taps 6 and 7 was not present.

In addition to dopamine and serotonin, *C. elegans* has two other catecholamine neurotransmitters, tyramine and octopamine. Worms deficient in *tdc-1*, which encodes tyrosine decarboxylase, lack both tyramine and octopamine, neurotransmitters known to play a role in locomotory behavior (Alkema et al., 2005). We analyzed tap habituation data for worms with a mutation in *tdc-1* that were missing both tyramine and octopamine. In the raster plots (Figure 4A), worms with a mutation in *tdc-1* showed shorter reversal responses, followed by a brief pause (represented by white segments) before transitioning to forward locomotion. Compared to wildtype worms, worms with a mutation in *tdc-1* displayed enhanced forward locomotion in both speed and duration (more, darker red), particularly at taps 6-7 that persisted until the final taps. Dispersal plots for worms with a mutation in *tdc-1* (Figure 4 B) showed dispersal data similar to wildtype worms. Quantification of the duration of forward and backward locomotion (Figure 4C) revealed there was greater forward locomotor sensitization (*p* < 0.001) and slightly deeper reversal habituation (*p* = 0.0309) at the final taps for worms with a mutation in *tdc-1* compared with wildtype animals, while retaining the transient peak in forward locomotion duration at taps 6-7.

**Figure 4.**
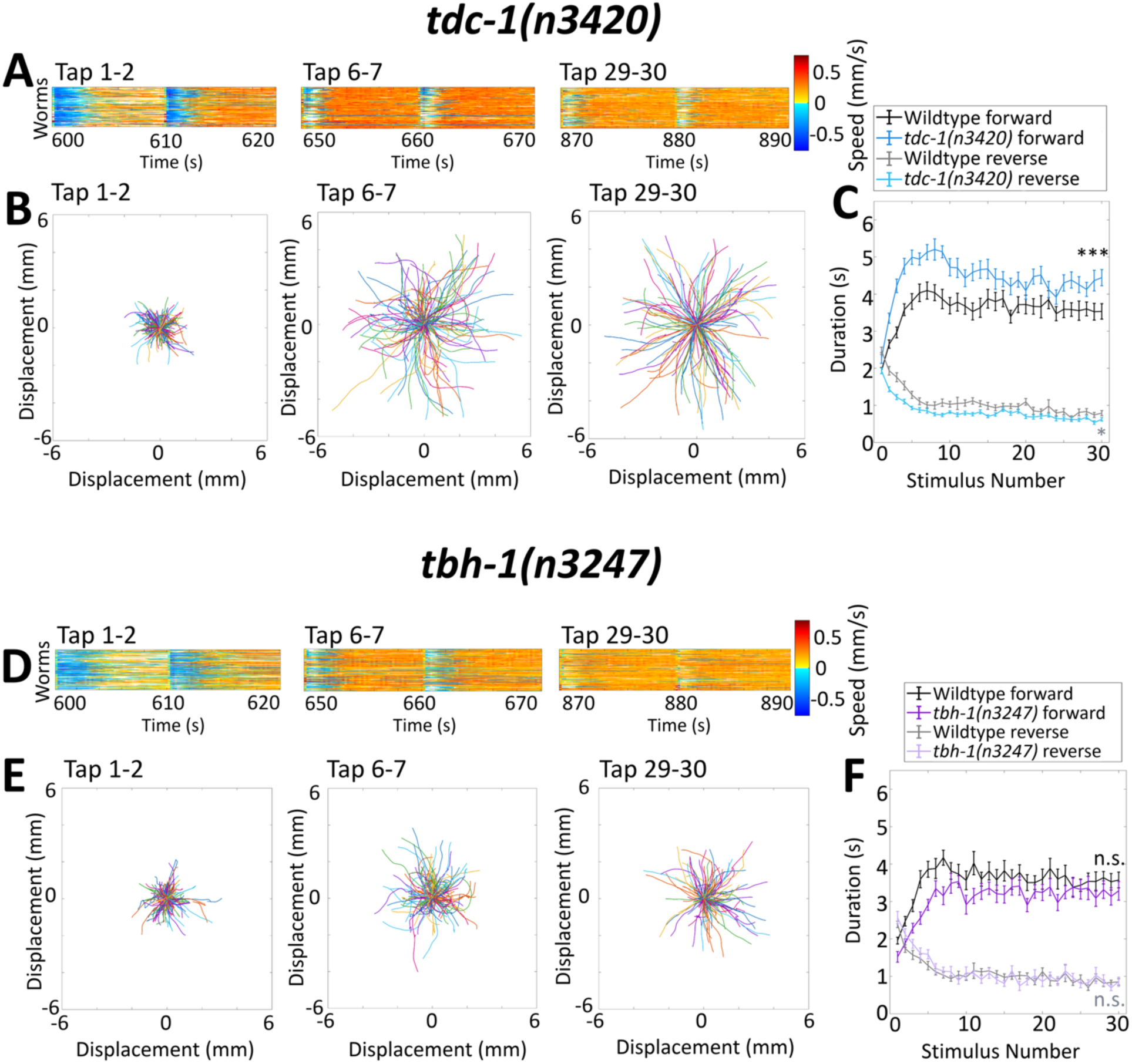
Locomotor behavior of monoamine mutants in response to 30 mechanical taps delivered at 10s intervals. Raster and dispersal plots depict individual worms’ responses during taps 1-2, 6-7, and 29-30. Line graphs show the mean durations of the first reversal and first forward movement following each tap for mutant and wildtype animals. Independent-samples t-tests on the mean reversal and forward locomotion durations across the final three taps (taps 28-30). Black asterisks indicate significant differences for forward movement; grey asterisks indicate significant differences for reversals (* *p* < 0.05, ** *p* < 0.01, *** *p* < 0.001; n.s., not significant). **(A-B)** Raster and dispersal graph for *tdc-1(n3420)*. **(C)** Mean duration for *tdc-1(n3420)*. **(D-E)** Raster and dispersal plots for *tbh-1(n3247)*. **(F)** Mean duration *tbh-1(n3247)*.

Worms deficient in *tbh-1*, which encodes tyramine β-hydroxylase, lack only octopamine. In the raster plots (Figure 4D), *tbh-1* mutants showed reduced forward locomotion following the initial taps compared to wildtype worms. However, forward locomotion progressively increased with repeated taps, reaching the same level as wildtype by the final taps. The dispersal plots also revealed that *tbh-1* mutants travelled less, as shorter trajectory paths were observed (Figure 4E). When looking at the mean duration of forward and backward movement worms with a mutation in *tbh-1* showed a lower response of forward locomotion during the first 10 taps; however, it appeared to reach a similar duration as wildtype worms at the final taps. For duration of backward locomotion, there were no differences observed in *tbh-1* mutants from wildtype worms.

## Discussion

Although habituation is often framed as allowing animals to ignore irrelevant stimuli to free cognitive resources, Ardiel et al. (2017) presented an alternative explanation: animals may actually be shifting their overall behavioral strategy to better avoid the stimuli. They found that habituation to ASH stimulation was not merely the ignoring of stimuli that may be fatal to *C. elegans*, but rather a strategy to promote dispersal from a dangerous locale (Ardiel et al., 2017). Here, we expanded on the idea that habituation is an adaptive shift in behavior by investigating this phenomenon with a different stimulus: a mechanosensory tap. Although there are clear differences in habituation between worms stimulated via a tap versus ASH stimulation, such as more rapid and deeper habituation to tap stimuli, a behavioral shift towards increased forward locomotion was observed in response to both stimuli. Thus, along with the findings in Ardiel et al. (2017), our results support the notion that habituation (decrease) of a response may not occur in isolation, but is part of an integrated and adaptive behavioral strategy in which habituation of one component of a behavior is accompanied by a facilitation or sensitization of another component of behavior, Together, these changes in response components may be adaptive and enhance a worms ability to move as far as possible away from the site of stimulation.

Similar to Ardiel et al. (2017), we found that neuropeptides, specifically PDF, were crucial for increased dispersal trajectory resulting from repeated taps (Figure 2B; Figure 2E). Interestingly, *pdfr-1* mutants still displayed a greater level of arousal than *egl-3* mutants, especially during the 6th and 7th tap, suggesting that there may be other neuropeptides involved in the behavior as well (Figure 2C; Figure 2F). The observation that worms with a mutation in *egl-3* showed neither habituation of reversal duration, nor sensitization of forward duration suggests a very important role of multiple neuropeptides in these forms of plasticity.

We found that many neuromodulators, not just neuropeptides, alter this locomotory arousal in different ways. Previous studies have shown that dopamine signaling is essential for regulating locomotion in response to environmental conditions, such as food availability (Sawin et al., 2000), behavioral adaptation to sensory stimuli (Sanyal et al., 2004), and learning (Kindt et al., 2007). Consistent with these established findings, *cat-2* mutants showed longer reversal and forward locomotor responses compared to wildtype worms over repeated mechanical stimulation (Figure 3C), supporting its role in modulating locomotor responses to sensory experience.

When looking at the dispersal graphs, there appears to be no difference in the overall displacement covered by *cat-2* mutants. However, in contrast to the observation that wildtype animals progressively adopted more linear locomotion, *cat-2* mutants continued to display frequent directional changes throughout the 30 taps (Figure 1B; Figure 3B). As dopamine is known to be involved in precise motor control in *C. elegans* (Muralidhara & Hardege, 2025; Omura et al., 2012), we hypothesize that intact dopamine signaling may also be necessary for the regulation of trajectory curvature. To quantify differences in their trajectory curvature adjustments, we calculated the difference between total distance traveled and the net displacement over the 30 taps, with a higher difference score indicating less direct locomotor trajectories (Supplementary Figure 2). We found that dopamine-deficient mutants covered a greater distance than wildtype worms after the 6th tap, suggesting that these mutants expended consistent extra motor output to change direction without getting further away from the site of stimulation. Based on these observations, we hypothesized that as repeated mechanical stimulation becomes less behaviorally salient, animals may progressively reduce directional adjustments and adopt more direct and potentially efficient locomotor trajectories.

In *C. elegans*, mutations in the serotonin synthesis gene *tph-1* decreased dwelling durations and increased roaming durations (fast locomotion of sustained straight displacement) (Sze et al., 2000). This in contrast worms with mutations in *pdfr-1*, which showed increased dwelling behavior (slow forward and backward locomotion with little overall displacement on a bacterial lawn) (Flavell et al., 2013). Interestingly, *tph-1* was not opposite to mutations in *pdfr-1* in this locomotory behavior after taps, with our findings showed that *tph-1* mutants reach a similar forward and backward duration during the last taps. However, the typical hump at taps 6 and 7 is not present in the *tph-1* worms. This suggests that serotonin may play a role in some types of locomotory arousal and not others.

In our analyses, we saw that tyramine and octopamine had different locomotory arousal in response to repeated taps. While worms with a mutation in *tdc-1* were found to have significantly higher levels of locomotory arousal at the final taps compared to wildtype worms, worms with a mutation in *tbh-1* were not significantly different when compared to wildtype animals (Figure 3EF). Although increased locomotory arousal in tyramine-deficient animals may be a result of defects in reversal behavior, as was observed as a decreased baseline backward duration, a decrease in baseline forward duration was observed in these mutants as well, which did not seem to affect reversal behavior (Alkema et al., 2005; Supplementary Figure 1A).

Interestingly, while worms with mutations in *egl-3* and showed both reduced habituation and sensitization levels (Figure 2C), other strains, such as *pdfr-1*, *cat-2*, and *tdc-1* showed different effects on habituation and sensitization (Figure 2F; Figure 3C; Figure 4C). Furthermore, we can also see that there is a prolonged faster speed at which *cat-2* worms moved forward, signifying multiple modes of locomotory arousal occurring: duration and speed without changes in duration of the response (Figure 3A). Thus, a future direction for this study would be to investigate the mechanisms underlying the increase in forward speed.

In summary, our thorough approach to investigating multiple behavioral components of *C. elegans* reveals that, similar to optogenetic activation of the ASH nociceptive neurons, worms also display an adaptive behavioral shift to a natural mechanosensory tap stimulus, as demonstrated by a decrease in reversal duration and an increase in forward duration. Furthermore, this behavioral shift promotes more efficient escape trajectories using multiple strategies, as seen from longer, faster, and straighter forward dispersal paths. We find that neuromodulators play a role in this adaptive shift in different ways. While neuropeptides, specifically PDF, increase locomotory arousal, dopamine and tyramine dampen this arousal. Dopamine is also responsible for promoting a straighter trajectory over taps, optimizing a worm’s escape route. Together, different neuromodulators act to sculpt the response of the animals to repeated stimulation by integrating a number of different response components to produce in integrated adaptive response to the situation. These data demonstrate how much more complex habituation is than simply learning to ignore a stimulus. Looking at a single response component does not give a full picture of the complexity of the overall response to repeated stimulation.

## Author Contributions

Conceptualization: A.S., M.K., Y.N., C.H.R.

Funding Acquisition: C.H.R.

Data collection: A.S., M.K., Y.N.

Data analysis: A.S.

Writing - Original Draft: A.S., M.K., Y.N.

Writing - Review & Editing: A.S., M.K., Y.N., C.H.R.

Supervision: C.H.R.

## Acknowledgments

Some strains were provided by the CGC, which is funded by NIH Office of Research Infrastructure Programs (P40 OD010440).

