## Supplementary Figures for "Neuromodulators are involved in the adaptive shift in response strategy"

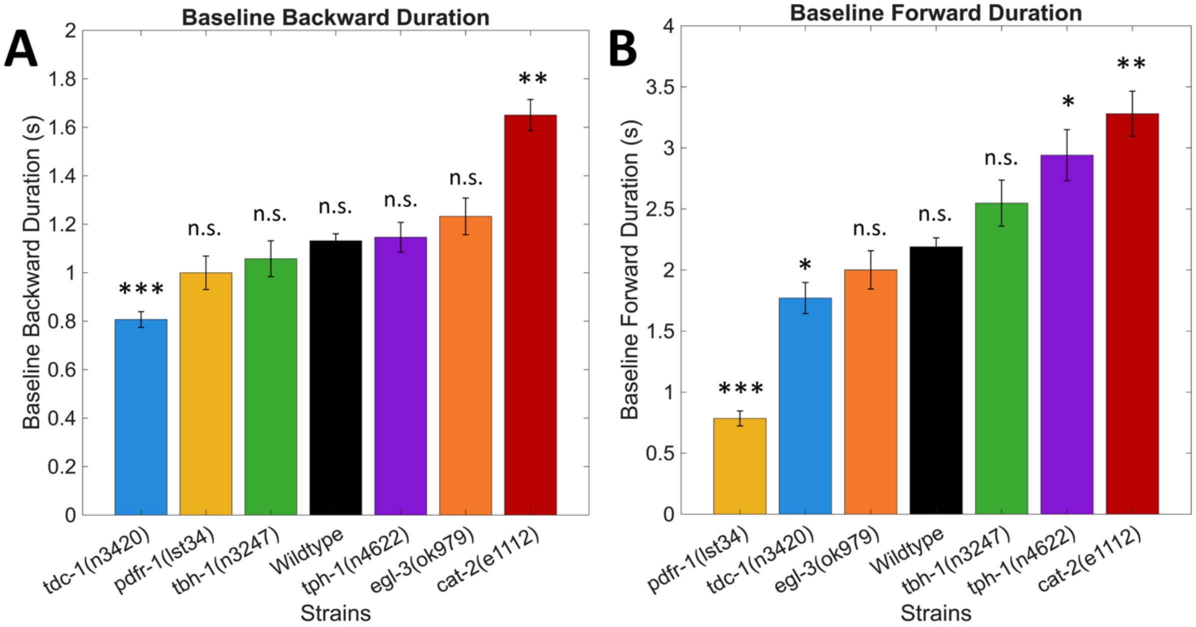



**Supplementary Figure 1. Comparison of baseline reversal and forward locomotion durations across strains (A)** Baseline reversal duration and **(B)** baseline forward locomotion duration. The duration of each consecutive reversal and forward movement was quantified during the 5 minutes baseline recording before the first tap was delivered. For each mutant strain, Student’s *t*-tests were performed to compare reversal and forward locomotion durations between mutant plates and their corresponding wildtype control plates tested on the same day. *P*-values were adjusted for multiple comparisons using false discovery rate (FDR) correction, with a significance threshold of $\alpha = 0.05$ (* $p < 0.05$, ** $p < 0.01$, *** $p < 0.001$; n.s., not significant).

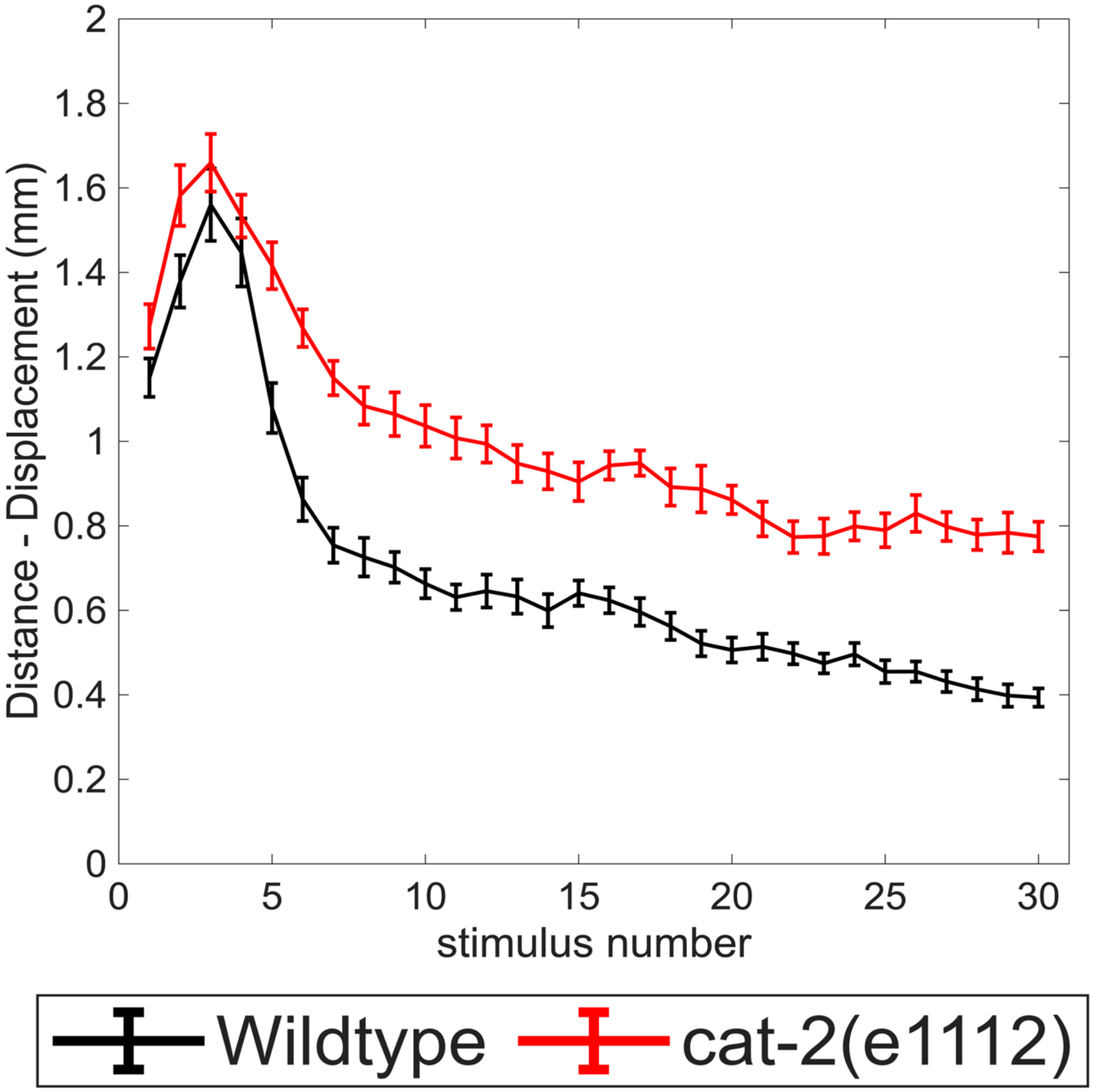


**Supplementary Figure 2. Comparison of post-reversal forward movement distance subtracted by displacement** 20 seconds after each tap. The dispersal plots revealed that *cat-2* mutants showed more curved locomotor trajectories than wildtype animals, despite having similar net displacements. To quantify differences in trajectory, we subtracted net displacement (the straight-line distance between the starting and ending position, in mm) from the total distance travelled (in mm) during post-reversal forward locomotion following each tap. Greater values indicate less direct trajectories. Here, we observed that *cat-2* mutants indeed had longer post-reversal forward movement compared to wildtype, particularly from tap 6 onward, coinciding with the transient peak in forward locomotion duration observed in wildtype animals.
